# Spatial transcriptomics and hormone reporter imaging characterize adventitious root primordia in poplar

**DOI:** 10.64898/2026.12.12.772323

**Authors:** Ruikang Zhang, Xinya Lu, Xiaotong Chen, Jiayin Liu, Amanda Minner, Nicole Ann Freeman, Aniket Singh, Bhanu P. Petla, Senthil Subramanian, M. Shahid Mukhtar, Haiying Liang

**Affiliations:** Department of Genetics and Biochemistry, Clemson University, Clemson, SC 29634, USA; Department of Biology and Microbiology, South Dakota State University, Brookings, SD 57007, USA

**Keywords:** adventitious root primordia, *Populus* × *euramericana*, spatial transcriptomics, two-photon imaging, phytohormone responses

## Abstract

Adventitious rooting enables vegetative propagation of poplar, yet how hormone responses and gene expression are organized within developing root primordia remains unclear. We used two-photon imaging to localize auxin and cytokinin reporter signals in *Populus* × *euramericana* ‘Ogy’. In separate material, we used Stereo-seq to profile two stem sections, one at primordium formation and one at root emergence. The reporter signals partially overlapped in an imaged primordium, with the cytokinin-responsive signal extending farther toward its margin. Hormone-response scores varied within primordia, and cytokinin-response scores were below the section mean across most of the primordium at the formation stage. In both sections, 299 genes had higher expression and 254 had lower expression in primordia than in the remaining stem tissue. Loci annotated as *SCARECROW*, *HCT* and *RSS3*-like also met enrichment criteria in both sections when the cambial zone alone served as the reference. In each section, a larger proportion of bins showed S-like or G2/M-like transcriptional evidence inside the primordium than outside it. Among the auxin, cytokinin and abscisic acid response scores, the cytokinin score showed the strongest positive correlation with primordium pseudotime in each section. Pseudotime was also strongly associated with detection depth. In a separate assay, fluridone reduced rooting by an average of 19.22 percentage points relative to water controls across four repeats. These findings identify spatial differences in hormone responses and prioritize genes for functional studies of adventitious rooting in poplar.

## 1. Introduction

Adventitious roots (ARs) are post-embryonic roots that originate from non-root tissues, such as stems and leaves [1]. They develop during normal growth or in response to stresses such as wounding and flooding [2,3]. In stem cuttings, AR formation enables vegetative propagation and plant establishment, making rooting capacity important in horticulture and forestry, particularly for clonally propagated trees such as *Populus* [1,4]. Poplar ARs commonly arise in association with vascular tissues, with the cambium and phloem proposed as sources of root-forming cells [5]. Rooting capacity differs among poplar genotypes [2]. Lv et al. [5] divided poplar AR development after stem excision into four stages: wound sensing (Stage 0), polar auxin transport to cells near the wound site (Stage 1), formation of the root primordium at the stem base (Stage 2) and emergence of the AR tip from the stem (Stage 3). Characterizing primordium formation and root emergence within this vascular context can help clarify how stem tissues give rise to new roots in woody plants.

AR development is regulated by interacting hormone pathways, among which auxin biosynthesis, polar transport and signaling are central to rooting competence and primordium initiation [1,6–8]. In *Arabidopsis* leaf cuttings, founder cells divide to form the root primordium, and this transition involves a switch from *WOX11/12* to *WOX5/7* expression [9]. In this system, Zhai et al. [10] detected auxin-responsive reporter activity in founder cells and developing primordia, whereas a cytokinin-responsive *ARR5* reporter was undetectable in these tissues. Cytokinin signaling contributes to tissue patterning during the transition from the root primordium to the root apical meristem [10]. In the developing meristem, the same study detected *ARR5* reporter activity in the root cap and vascular regions, whereas the auxin-responsive signal was confined to the stem cell niche. In poplar, cytokinin-responsive genes were expressed in primordia at both the primordium formation and root emergence stages [5]. The effects of abscisic acid (ABA) on adventitious rooting depend on context and concentration: exogenous ABA suppressed AR formation in *Arabidopsis* hypocotyls [11], whereas in cucumber explants ABA promoted rooting at low concentrations, most strongly at 0.05 μM, and reduced it at 1 μM [12]. Hormone-associated signals during AR formation thus depend on the system and developmental stage examined, and their interpretation depends on the readout used.

Hormone-responsive reporters visualize the output of selected response elements, whereas describing the broader transcriptional organization of developing primordia requires gene-expression measurements that retain anatomical relationships with surrounding stem tissues. Unlike bulk RNA sequencing of whole stem segments or dissociation-based single-cell and single-nucleus sequencing, spatial transcriptomics preserves the location of transcripts within tissue sections. Stereo-seq (spatial enhanced resolution omics-sequencing) captures polyadenylated RNA on arrays of spatially barcoded DNA nanoballs, whose capture sites can be aggregated into bins for regional comparisons [13]. In the developing maize ear primordium, Stereo-seq identified 12 cell types, four of them newly defined and located mainly in the inflorescence meristem, and resolved three meristem subtypes [14]. In *Arabidopsis* leaves, it distinguished upper from lower epidermal cells and revealed cell-type-specific expression gradients from the main vein to the leaf edge [15]. In poplar, a spatial transcriptomic analysis of AR development in stem segments from tissue-cultured plantlets rooted on auxin-containing medium mapped gene expression in primordia and surrounding stem tissues, described the distributions of hormone-responsive genes and inferred a putative transcriptional trajectory from cambium cells to root primordium cells [5]. Because the cambium is a proposed source of root-forming cells, expression features that distinguish primordia from the remaining stem tissue may also be present in the cambial zone, and comparison with the remaining stem tissue alone cannot show which features are specific to primordia.

In this study, we asked which primordium-enriched expression features remained evident when the anatomically delineated cambial zone of the same section served as the reference, and how hormone responses and transcription were organized within primordia. We examined AR primordia in *Populus* × *euramericana* ‘Ogy’, a hybrid whose cuttings root readily without auxin treatment [2,16], using plants carrying AuxCySensor, a dual auxin–cytokinin reporter [17,18]. Two-photon imaging recorded reporter signals in primordia, and Stereo-seq profiled one stem section each at primordium formation (Stage 2) and root emergence (Stage 3), in which primordia were compared with the remaining stem tissue and with the cambial zone. A separate rooting assay tested whether fluridone, a carotenoid-biosynthesis inhibitor used to reduce ABA accumulation [19], altered the rooting of ‘Ogy’ cuttings.

## 2. Methods

### 2.1 Plant material, TPIF imaging and rooting assays

Two-photon-induced fluorescence (TPIF) imaging used *Populus* × *euramericana* ‘Ogy’ expressing AuxCySensor, comprising auxin-responsive DR5-driven nuclear enhanced green fluorescent protein (eGFP) and cytokinin-responsive TCSn-driven nuclear tdTomato (DR5:eGFP:NLS::TCSn:tdTomato:NLS) [17,18]. Stem cuttings were maintained at 25 °C and 70% relative humidity under a 16-h light/8-h dark photoperiod and sampled at 30 days. Basal stem segments containing AR development sites were excised after removing emerged roots. Segments approximately 2–3 cm long were supported in potato tissue, sectioned at 300 µm using a Leica VT1200S vibratome, mounted in 5% (v/v) glycerol and imaged shortly after sectioning.

Images were acquired using an Olympus FV1000MPE multiphoton scanning laser microscope. An InSight DS+ laser (Spectra-Physics) with an average power of 1.45 W at 950 nm excited eGFP and tdTomato, detected at 500–540 nm and 580–640 nm, respectively. Cell-wall autofluorescence was excited with a Mai Tai laser with an average power of 0.85 W at 750 nm and collected at 400–450 nm. Sections were surveyed at 4× to locate candidate primordia based on nuclear density and distribution, followed by a 25× z-stack acquisition. Laser power and detector gain were adjusted by specimen and imaging depth; fluorescence intensities were interpreted qualitatively.

For rooting assays, ‘Ogy’ cuttings were collected from approximately three-year-old, regularly pruned stock plants established from rooted cuttings at the Clemson University greenhouse facility. Cuttings were approximately 10 cm long, and their basal 2 cm were immersed for 1 min in 1 μM fluridone, 50 μM ABA, or tap water. Cuttings were then inserted into a substrate containing peat moss:vermiculite:perlite at a mass ratio of 4:0.4:2 and maintained in a temperature-controlled mist chamber at 22–23 °C and 98–99% relative humidity, with a misting cycle of 14 min off and 6 s on. Rooting rates were recorded 10–14 days after excision. The experiment was repeated four times, with 15–20 cuttings per treatment. Rooting-rate differences between fluridone-treated and water-control cuttings were expressed in percentage points and evaluated using a two-sided paired *t*-test across four experimental repeats.

### 2.2 Stereo-seq and preprocessing

Two stems of *Populus* × *euramericana* ‘Ogy’ containing root primordia were processed using the STOmics Stereo-seq Transcriptomics V1.3 fresh-frozen tissue protocol (Version B) and 0.5 × 0.5-cm chips. The stems were taken from greenhouse-grown AuxCySensor plants, and the cuttings were rooted without exogenous hormone treatment. Optimal cutting temperature (OCT) embedding, rapid dry-ice freezing, −80 °C storage, chip mounting and methanol fixation were performed following the general plant workflow of Wang et al. [20].

Tissue blocks were equilibrated for 30 min at −15 °C and sectioned at a thickness of 10 µm. Fixed sections were stained with Qubit ssDNA reagent and imaged using a Leica DM6 M K3M microscope with a 10× objective and GFP filter set (450–490 nm). Permeabilization for mRNA capture lasted 18 min, followed by reverse transcription. Library preparation followed the STOmics fresh-frozen protocol (Version B), with Qubit dsDNA High Sensitivity quantification and High Sensitivity D5000 TapeStation assessment. Libraries were prepared and sequenced at Spatial Profiling and Analyses Resources, Clemson University.

Sequencing data from Sample1 (Root1_Y40012KA12) and Sample2 (Root2_Y40012JC11) were processed using the Stereo-seq Analysis Workflow (SAW) v8.3.0 [21]. Sample1 was assigned to Stage 3 and Sample2 to Stage 2 based on primordium morphology in the ssDNA images. Reads were aligned to the *Populus trichocarpa* NCBI v4.1 nuclear reference using the Ptrichocarpa_NCBI_v4.1_nuclear_SA13 index, and expression matrices were analyzed at bin50 resolution, approximately 25 µm per bin [13]. Technical and non-endogenous features were excluded from gene-level testing. Sections were analyzed separately unless specified otherwise. Regional detection-depth summaries used retained bins and defined detection as the presence of at least one molecular identifier (MID) per gene per bin.

### 2.3 Whole-section clustering and broad anatomical annotation

Computational analyses were implemented in Python 3.11 using Scanpy, AnnData, NumPy, pandas, SciPy, scikit-learn and Matplotlib. For whole-section clustering, genes detected in fewer than 10 bins were removed, and 3,000 highly variable genes were selected using analytic Pearson residuals [22,23]. Pearson residuals were computed using full library depths and an overdispersion parameter of 100, and clipped to ±√*N*, where *N* denotes the number of spatial bins. Principal-component analysis (PCA) retained up to 40 components. Among the first 30 components, those with a maximum absolute Spearman correlation with log-transformed MID counts or detected-gene counts <0.45 were retained; if fewer than 10 qualified, the 10 least depth-associated components were used. A 20-neighbor cosine-distance graph supported Uniform Manifold Approximation and Projection (UMAP) [24] and Leiden clustering [25], with final resolutions of 0.25 for Sample1 and 0.20 for Sample2.

Broad anatomical identities were evaluated using predefined marker modules for xylem, cambium, phloem, pith, vascular or ray parenchyma, cortex, periderm, and epidermis. Spatial module scores were Gaussian-smoothed and scaled within sections. For cluster annotation, mean module scores were standardized across clusters. A maximum standardized score <0 defined unresolved clusters, and a best-to-second-best margin <0.20 defined mixed clusters. Labels were interpreted as provisional, broad anatomical annotations.

### 2.4 Root primordium region definition and differential expression

Primordium regions of interest (ROIs) were manually delineated in each section. Cambial zones were defined independently of expression by tracing inner and outer boundaries on registered ssDNA images, applying these as annular regions in spatial coordinates, and excluding primordium bins. Within each section, primordium expression was compared separately with all remaining tissue, including the cambial zone, and with the cambial zone alone. Differential expression was assessed using two-sided Wilcoxon rank-sum tests with Benjamini–Hochberg correction across genes within each contrast [26]. Primordium-versus-rest log₂ fold changes were calculated from counts per million (CPM) as log₂[(CPM_primordium + 0.5)/(CPM_rest + 0.5)]. Protein-coding differentially expressed genes (DEGs) were defined by a false discovery rate (FDR) <0.05, |log₂FC| ≥1 and CPM ≥1 in the higher-expression group. Upregulated and downregulated sets were compared separately using the Jaccard index (intersection/union), with sensitivity analyses at |log₂FC| thresholds of 0.5, 1.0 and 1.5 while keeping all other criteria unchanged. For primordium-versus-cambium comparisons, Scanpy Wilcoxon tests used normalized, log-transformed bin-level expression, whereas log₂ fold changes were calculated from pooled raw-count CPM as log₂[(CPM_primordium + 0.1)/(CPM_cambium + 0.1)]. DEGs required FDR ≤0.05, |CPM-based log₂FC| ≥1, maximum regional CPM ≥1 and detection in ≥5% of bins in the higher-CPM region. Each sample was represented by a single section, and spatial bins were not treated as independent biological replicates. Differential-expression results were interpreted as within-section spatial evidence, and cross-section comparisons were descriptive.

### 2.5 Functional enrichment

Gene Ontology (GO) and Kyoto Encyclopedia of Genes and Genomes (KEGG) pathway overrepresentation analyses used g:Profiler, *P. trichocarpa* annotations and NCBI GeneIDs [27]. Inputs required FDR <0.05, |log₂FC| ≥1 and CPM ≥1 in the relevant group. Upregulated and downregulated sets were analyzed separately for each section, as well as their shared sets, with explicit, separately defined expressed-gene backgrounds and a service-level FDR threshold of 0.05. GO and KEGG results were interpreted for service-recognized genes annotated in the relevant collection; identifier failures were checked in archived responses and did not indicate the absence of expression or function.

### 2.6 Spatial mapping of hormone responses, reporter expression and cell-cycle evidence

Hormone-response module *z*-scores for auxin, cytokinin and ABA were used to characterize spatial variation in hormone-response signatures within each section. Spatial maps were displayed using Gaussian smoothing with *σ* = 0.4 bins while preserving the tissue mask.

Counts for the auxin-responsive *GFP* reporter feature (REPORTER_sGFP) were extracted from the bin50 matrix stored in Gene Expression Format (GEF), aligned to filtered spatial coordinates and displayed with one-bin Gaussian smoothing. An AR-related gene resource comprised 88 Potri loci in 49 groups. Potri v4.1 loci were mapped to NCBI LOC identifiers using genomic coordinate overlap between Phytozome and NCBI annotations: 81 loci had high-confidence reciprocal unique mappings, four had medium-confidence reciprocal mappings and three had low-overlap matches that remained provisional. Whole-section maps of genes from this resource used log1p-transformed counts per 10,000 (CP10K), one-bin Gaussian smoothing and shared per-gene scales across sections.

For cell-cycle scoring, a 54-locus Potri panel was mapped between Phytozome v4.1 GFF3 and NCBI/SAW GTF annotations by coordinate overlap. High-confidence reciprocal unique and medium-confidence reciprocal mappings were used for scoring; low-overlap mappings were excluded. Within primordium ROIs, log1p(CP10K) signals were aggregated within homologous gene families and averaged across independent modules to limit weighting by paralog number and module size. Evidence ranks were calculated within each section among positive-signal bins. Conservative phase assignments required a core-rank score ≥0.60, support from at least two core modules and a proliferation-rank score ≥0.75. Bins were classified as having no strong phase evidence, proliferation support only, S-like evidence, G2/M-like evidence or mixed S/G2M evidence. Categorical assignments were not smoothed and represented bin-level transcriptional evidence rather than individual-cell phases.

### 2.7 Primordium clustering and annotation

Primordium bins with <20 detected genes and genes detected in <5 bins were removed. Counts were normalized to 10,000 per bin across the 22,874 retained genes and log1p transformed. Two thousand highly variable genes were selected using the Seurat method implemented in Scanpy. PCA retained 30 components, and a 15-neighbor graph was constructed using the first 25 components. Leiden resolution 0.4 was selected, and the top 30 marker records per cluster were retained.

Manual annotation integrated a 31-entry primordium marker panel, cluster markers and a 44-entry tissue-reference panel with expression specificity, sample composition and mapping uncertainty (Tables S3.5.2–S3.5.4). Detection fractions and mean expression were examined by cluster and sample, with zero-expression bins included in the means. Positive statistical support required a positive log fold change and an adjusted *P* < 0.05 in pooled comparisons of each cluster against all other clustered primordium bins, rather than within-sample tests. Related family members were not treated as independent evidence in support of the annotation. Unsupported clusters remained unassigned; other labels represented provisional transcriptional programs.

Candidate summaries and spatial maps used unsmoothed clustering-normalized values. Unclustered bins and unavailable normalized values were excluded rather than imputed as zero.

### 2.8 Diffusion pseudotime analysis and feature projection

We performed exploratory diffusion pseudotime (DPT) analysis on all primordium ROI bins, including those excluded from clustering, and fitted primordium-only DPT models jointly across both sections and separately within each section [28]. For the joint primordium-only DPT model, the selection of the trajectory group containing the computational root was guided by the proportion of bins from Sample2 (Stage 2) and by evidence of proliferation. Hormone scores were matched to trajectory observations by exact matching of spatial-bin identifiers. Expression of selected candidate genes was normalized to counts per 10,000 across the full count matrix and log1p transformed without subset renormalization. Graph averaging was applied only to candidate-expression displays; correlations and quantitative summaries used unsmoothed expression, and detection was defined as raw counts > 0. Hormone projections used existing mildly smoothed scores, with descriptive correlations with DPT reported separately for smoothed and unsmoothed scores.

Five quantile groups were defined from the joint primordium-only DPT values pooled across both sections, using the same boundaries for both samples. Detection fractions and mean unsmoothed expression of candidate genes were summarized separately by sample and group, with zero-expression bins included in the means. Unsmoothed hormone scores were summarized by medians and interquartile ranges without within-group standardization. Sample-specific subsets retained their joint DPT values without rescaling.

We also fitted primordium–cambial-zone DPT models using bins from both anatomical regions, jointly across both sections and separately within each section. Following technical-feature exclusion and gene filtering, counts were normalized, log1p transformed and processed through highly variable gene selection, scaling, PCA and neighbor-graph construction [22,29]. The computational root was the cambial bin with the highest weighted degree in the neighbor graph among Sample2 bins for the joint model and among bins from the corresponding sample for each independent model. DPT was calculated and rescaled to 0–1 within each model [28]. Spearman correlations assessed associations between DPT and detection-depth metrics recorded after technical-feature exclusion but before gene filtering. Trajectory displays retained the saved diffusion coordinates and DPT values without refitting. Independent orderings were not aligned to a common temporal scale, and neither DPT nor its quantile groups were interpreted as establishing developmental timing or a cambium-to-primordium lineage.

## 3. Results

### 3.1 Auxin-responsive eGFP and cytokinin-responsive tdTomato were detected during AR development

Two-photon fluorescence imaging of vibratome sections from AuxCySensor stem cuttings revealed auxin- and cytokinin-responsive reporter activity in tissues containing AR primordia. Auxin and cytokinin responses were visualized using DR5-driven nuclear-localized eGFP and TCSn-driven nuclear-localized tdTomato, respectively. In a specimen annotated as an early-stage AR sample, eGFP fluorescence formed a localized cluster within the putative AR primordium. Auxin-responsive eGFP signals were also detected in the surrounding tissue, but fluorescence appeared brightest within the primordium (Fig. 1A, panel 1).

**Fig. 1.**
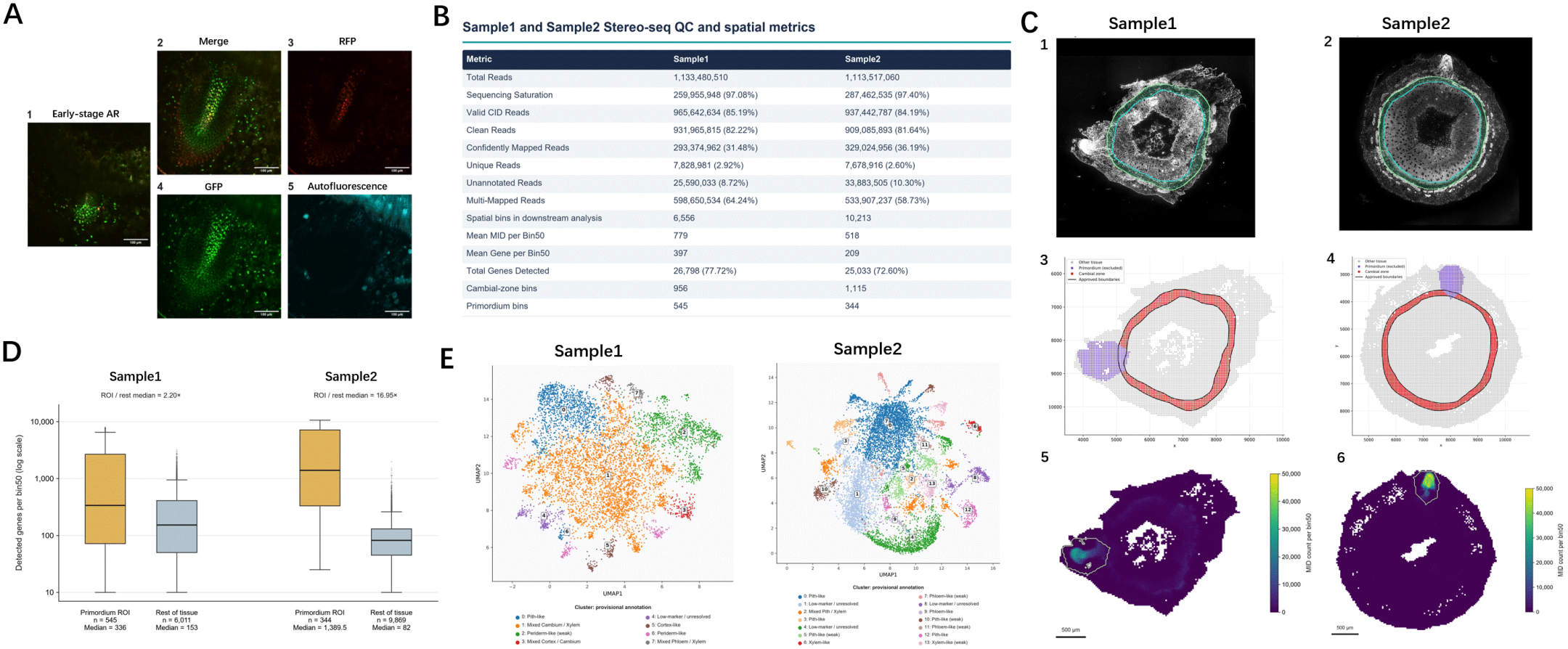
Hormone-reporter imaging of adventitious root primordia and Stereo-seq overview of two *Populus* stem sections. (A) Two-photon fluorescence images of vibratome sections from *Populus × euramericana* (Ogy) stem cuttings expressing AuxCySensor. (1) An early-stage adventitious root (AR) specimen showing localized reporter fluorescence in a putative AR primordium. (2–5) A separate specimen shown as (2) the merged image, (3) TCSn-driven tdTomato (RFP, red fluorescent protein, cytokinin response), (4) DR5-driven eGFP (GFP, green fluorescent protein, auxin response) and (5) cell-wall autofluorescence (cyan). Both reporters are nuclear localized. Scale bars, 100 µm. (B) Stereo-seq sequencing and spatial quality-control metrics for Sample1 and Sample2. Values in parentheses are percentages calculated with metric-specific denominators. Total genes detected are expressed relative to the 34,479 genes in the *Populus trichocarpa* NCBI v4.1 reference annotation. Mean MID and gene counts per bin50 (approximately 25 × 25 µm) describe the tissue-covered region. Spatial bins in downstream analysis are the QC-retained bins; cambial-zone and primordium bins are the two regions of interest (ROIs) shown in C. (C) Anatomical context and spatial ROIs of Sample1 (left) and Sample2 (right). (1, 2) ssDNA images with the manually traced inner (cyan) and outer (green) boundaries of the cambial zone; the shaded band marks the zone. (3, 4) Spatial assignment of bin50 observations: primordium, purple; cambial zone, red; other tissue, gray. Black lines mark the traced cambial boundaries, and primordium bins were excluded from the cambial-zone group. Sample1 contains 545 primordium, 956 cambial-zone and 5,055 other-tissue bins; Sample2 contains 344, 1,115 and 8,754 bins, respectively. Axes show spatial coordinates (50 units per bin). (5, 6) Unsmoothed MID counts per bin50 across the 6,556 and 10,213 retained bins, on a shared linear scale of 0–50,000. White outlines delineate the primordium ROIs. Scale bars in 5 and 6, 500 µm. (D) Detected genes per bin50 in the primordium ROI and the remaining tissue of each section, plotted on a log scale. A gene was counted as detected with ≥1 MID in the bin. Boxes span the 25th–75th percentiles, center lines mark medians, whiskers extend to the most extreme values within 1.5 × the interquartile range, and dots are outliers. Medians are 336 (primordium, n = 545) and 153 (rest, n = 6,011) in Sample1, and 1,389.5 (n = 344) and 82 (n = 9,869) in Sample2, giving primordium-to-rest median ratios of 2.20 and 16.95. (E) Whole-section UMAP embeddings of Sample1 and Sample2, computed separately and containing eight and 14 expression clusters at Leiden resolutions of 0.25 and 0.20, respectively. Each point represents one bin50 observation. Cluster labels are marker-module-guided provisional anatomical annotations. Cluster numbers, colors and embedding coordinates are specific to each section.

In another specimen, both eGFP and tdTomato fluorescence were detected in primordium-associated tissue (Fig. 1A, panels 2–4). The merged image showed green auxin-responsive and red cytokinin-responsive signals intermingled in the central region of the primordium, indicating partial spatial overlap at the tissue level. At the primordium periphery, the two signals exhibited a more distinct spatial arrangement, with auxin response/eGFP fluorescence located relatively inward and cytokinin response/tdTomato fluorescence extending farther outward (Fig. 1A, panel 2). The individual tdTomato and eGFP channels illustrated the distribution of each reporter (Fig. 1A, panels 3–4), while the blue/cyan fluorescence channel provided a structural reference for the section (Fig. 1A, panel 5).

Together, these observations demonstrate detectable auxin- and cytokinin-responsive reporter activity in AR-associated stem tissue and reveal regional differences in reporter distribution within the illustrated primordium.

### 3.2 Stereo-seq profiles of two stem sections provide anatomical context for AR primordia and the cambial zone

To characterize the tissue context of AR primordia, we examined Stereo-seq profiles from two *Populus* × *euramericana* ‘Ogy’ stem sections designated Sample1 (Stage 3, root emergence) and Sample2 (Stage 2, primordium formation). Sequencing generated approximately 1.13 billion reads for Sample1 and 1.11 billion reads for Sample2, with sequencing saturation of 97.08% and 97.40%, respectively. Confidently mapped reads accounted for 31.48% of clean reads in Sample1 and 36.19% in Sample2. Expression was analyzed in bin50 spatial units of approximately 25 × 25 µm, with 6,556 bins in Sample1 and 10,213 bins in Sample2 retained for downstream analysis. Within the tissue regions, a mean of 779 MIDs and 397 genes per bin50 was detected in Sample1, compared with 518 MIDs and 209 genes per bin50 in Sample2. Using the *P. trichocarpa* NCBI v4.1 nuclear genome as the reference, 26,798 genes were detected in Sample1 and 25,033 in Sample2, representing 77.72% and 72.60% of the 34,479 genes in the reference annotation, respectively (Fig. 1B).

The ssDNA images provided an anatomical reference for the spatial expression profiles (Fig. 1C, panels 1–2). In both sections, the designated primordium regions were located within peripheral protrusions, with their bases adjacent to the manually delineated cambial zone (Fig. 1C, panels 1–4).

Separate whole-section expression analyses identified 8 clusters in Sample1 and 14 in Sample2 (Fig. 1E). Marker-module-guided annotations included pith-like, cortex-like and periderm-like groups in Sample1 and pith-like, xylem-like and phloem-like groups in Sample2. Marker-module maps showed spatially heterogeneous signals and uneven support across tissue categories (Supplementary Fig. 1A, B). These annotations were retained as provisional, with weak, mixed and unresolved assignments distinguished.

The designated primordium ROIs comprised 545 bins in Sample1 and 344 bins in Sample2. Cambial-zone ROIs were delineated by manually traced inner and outer boundaries on registered ssDNA images, independently of expression values, and contained 956 bins in Sample1 and 1,115 bins in Sample2 after exclusion of primordium bins (Fig. 1C, panels 3–4; Fig. 1B). These spatially defined regions provided a reference for subsequent characterization of primordium-associated transcription and comparisons with the cambial zone.

Detection depth was higher in the primordium ROIs than in the remaining tissue, defined as all retained bins outside the primordium ROI, including the cambial zone (6,011 bins in Sample1 and 9,869 in Sample2). Median MID counts per bin were 505 in the primordium and 210 in the remaining tissue in Sample1, and 2,236 and 104 in Sample2, corresponding to 2.40-fold and 21.50-fold higher medians in the primordium (Supplementary Fig. 1C). Median detected-gene counts per bin were 336 and 153 in Sample1 and 1,389.5 and 82 in Sample2, corresponding to 2.20-fold and 16.95-fold higher medians (Fig. 1D). In both sections, the bins with the highest MID counts and detected-gene counts lay in the primordium interior, and both measures were lower along parts of the ROI margins (Fig. 1C, panels 5–6; Supplementary Fig. 1D). Detected-gene counts increased with MID counts across bins in both sections (Supplementary Fig. 1E).

### 3.3 Primordium-associated DEG overlap and selected candidate genes across two sections

We compared each primordium ROI with the remaining tissue (rest), including the cambial zone, within the same section. Protein-coding genes meeting FDR < 0.05, |log₂FC| ≥ 1 and CPM ≥ 1 in the higher-expression group comprised 1,990 upregulated and 1,584 downregulated DEGs in Sample1 and 1,972 upregulated and 1,219 downregulated DEGs in Sample2. The sections shared 299 upregulated and 254 downregulated genes, with Jaccard indices of 0.0816 and 0.0996, respectively (Fig. 2A). Most DEGs did not meet the same directional criteria in both sections.

**Fig. 2.**
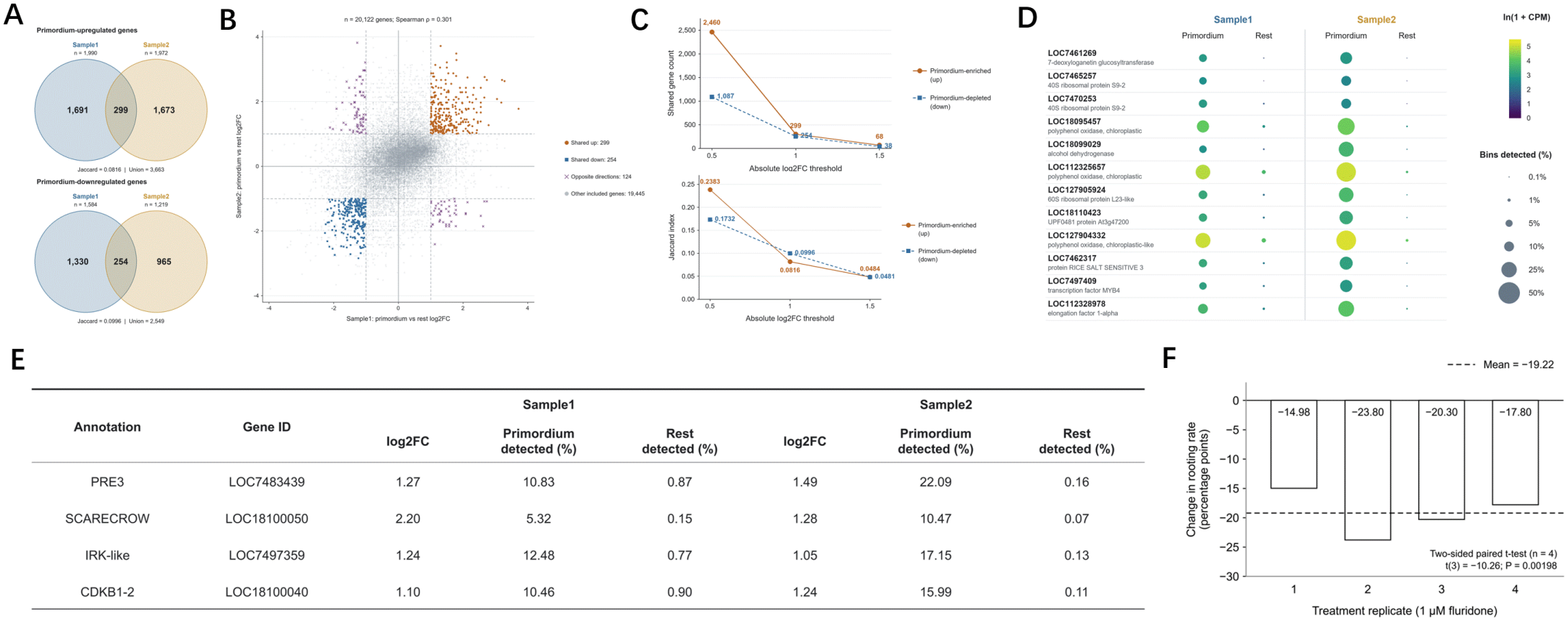
Primordium-associated differential expression shared between two stem sections and the effect of fluridone on rooting. (A) Overlap of primordium-upregulated (upper) and primordium-downregulated (lower) protein-coding genes between Sample1 and Sample2. Differentially expressed genes (DEGs) were identified within each section by comparing the primordium ROI with all remaining tissue (rest), and required FDR < 0.05, |log₂FC| ≥ 1 and CPM ≥ 1 in the higher-expression group. Upregulated sets contain 1,990 and 1,972 genes, with 299 shared (Jaccard index, 0.0816); downregulated sets contain 1,584 and 1,219 genes, with 254 shared (Jaccard index, 0.0996). Circle areas are schematic. (B) Primordium-versus-rest log₂FC in Sample1 and Sample2 for 20,122 protein-coding genes with CPM ≥ 1 in at least one comparison group in each section. Orange circles, 299 shared upregulated genes; blue squares, 254 shared downregulated genes; purple crosses, 124 genes meeting the DEG criteria in both sections with opposite directions; gray points, the remaining 19,445 genes. Dashed lines mark log₂FC = ±1 and solid lines mark zero. Spearman ρ = 0.301. log₂FC = log₂[(CPM_primordium + 0.5)/(CPM_rest + 0.5)]. (C) Sensitivity of the cross-section overlap to the fold-change threshold. Shared gene counts (upper) and Jaccard indices (lower) at |log₂FC| thresholds of 0.5, 1.0 and 1.5, with the FDR, CPM and gene-type criteria held constant. Orange circles with solid lines, upregulated sets; blue squares with dashed lines, downregulated sets. Shared upregulated counts are 2,460, 299 and 68, and shared downregulated counts are 1,087, 254 and 38. (D) Regional expression of 12 shared primordium-upregulated genes. Genes were selected from the 60 shared upregulated loci detected in ≥5% of primordium bins in both sections, and are ordered by the smaller of their two section-specific log₂FC values. Columns show primordium and rest for Sample1, then Sample2. Dot area represents the percentage of bins with detected transcripts; color represents ln(1 + regional CPM) on a common scale. Primordium/rest denominators are 545/6,011 bins in Sample1 and 344/9,869 bins in Sample2. (E) Expression of four annotation-selected candidates from the same 60-gene set: *PRE3*, *SCARECROW*, *IRK*-like and *CDKB1-2*. log₂FC compares primordium with rest, and detection is the percentage of bins with detected transcripts, using the denominators given in D. Values are rounded to two decimal places. (F) Change in rooting rate of ‘Ogy’ cuttings treated with 1 µM fluridone relative to the paired water control, in percentage points, for each of four treatment repeats (15–20 cuttings per treatment). The basal 2 cm of each cutting was immersed for 1 min before planting, and rooting was recorded 10–14 days after excision. The dashed line marks the mean change of −19.22 percentage points. Two-sided paired *t*-test across repeats, *t*(3) = −10.26, *P* = 0.00198.

Across 20,122 protein-coding genes with CPM ≥ 1 in at least one comparison group in each section, primordium-versus-rest log₂FC values showed a modest positive association (Spearman *ρ* = 0.301; Fig. 2B). Among genes meeting the strict DEG criteria in both sections, 124 had opposite directions: 50 were upregulated in Sample1 and downregulated in Sample2, whereas 74 showed the reverse pattern (Fig. 2B). These directions refer to primordium-versus-rest comparisons within each section.

With FDR, CPM and gene-type criteria held constant, lowering the absolute log₂FC threshold to 0.5 increased the shared upregulated and downregulated sets to 2,460 and 1,087 genes; raising it to 1.5 reduced them to 68 and 38 (Fig. 2C). Thus, overlap depended on the threshold, and exclusion from a shared set did not imply absent expression or an opposing change.

Of the 299 shared upregulated genes, 60 had primordium detection frequencies ≥5% in both sections. Genes were ranked by the smaller of their two section-specific log₂FC values, and the top 12 were selected for display. All 12 showed higher CPM and detection frequencies in primordium than rest in both samples (Fig. 2D).

From the same 60-gene set, four genes were selected using existing functional annotations and higher primordium-than-rest CPM and detection frequencies in both sections (Fig. 2E). LOC7483439, LOC18100050, LOC7497359 and LOC18100040 were annotated as *PRE3*, *SCARECROW*, an *IRK*-like receptor kinase and *CDKB1-2*, respectively. Primordium detection frequencies in Sample1 and Sample2 were 10.83% and 22.09% for *PRE3*, 5.32% and 10.47% for *SCARECROW*, 12.48% and 17.15% for *IRK*-like, and 10.46% and 15.99% for *CDKB1-2*. These representatives showed shared primordium-enriched expression and complemented the effect-size-selected top 12. Two additional shared upregulated loci, LOC7465237 (annotated as *E2FA*) and LOC7460939 (annotated as *LAX3*-like), were retained as sparse supplementary candidates because detection was below 5% in Sample1 for *E2FA* and in both samples for *LAX3*-like (Supplementary Table S3.3.1).

### 3.4 Spatial patterns of hormone-related transcription and cell-cycle evidence in adventitious root primordia

The precomputed, section-relative scores for auxin, cytokinin and ABA responses showed heterogeneous spatial distributions within the primordium ROIs and their surrounding tissue (Fig. 3A). Auxin-response maps contained interspersed positive and negative scores in both primordia, with lower-scoring regions in their interiors and localized higher-scoring patches toward portions of the margins (Fig. 3A, panels 1–2). The cytokinin-response map showed an extensive negative-score region within the Sample2 primordium, whereas Sample1 displayed a more localized low-score region among bins with near-zero or positive scores (Fig. 3A, panels 3–4). ABA-response scores were also spatially heterogeneous, with localized positive-score patches near parts of the primordium margins in both sections (Fig. 3A, panels 5–6).

**Fig. 3.**
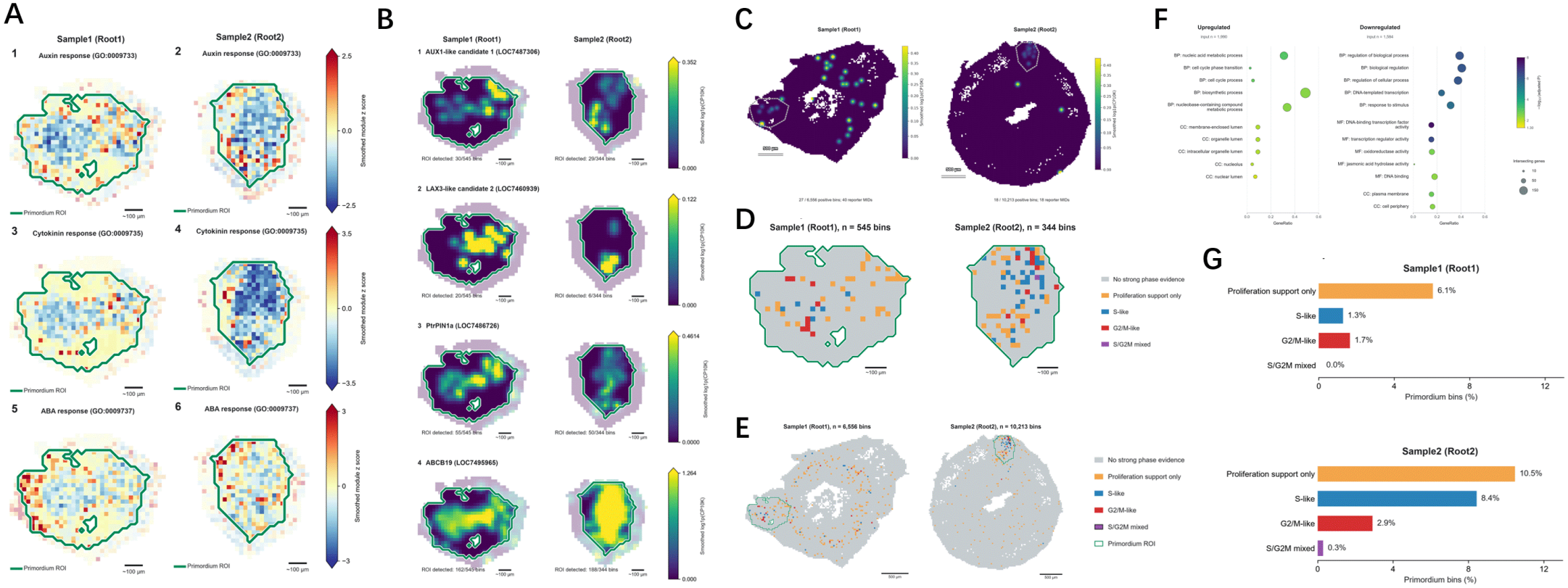
Hormone-related transcription, reporter transcripts and cell-cycle-associated evidence in adventitious root primordia. (A) Spatial distributions of hormone-response module scores around the primordium ROIs of Sample1 (left) and Sample2 (right). (1, 2) Auxin response (GO:0009733); (3, 4) cytokinin response (GO:0009735); (5, 6) abscisic acid (ABA) response (GO:0009737). Colors show section-relative module z-scores after Gaussian smoothing with σ = 0.4 bins (approximately 10 µm). Each hormone uses one zero-centered scale for both samples: ±2.5 for auxin, ±3.5 for cytokinin and ±3.0 for ABA; colorbar extensions indicate values beyond these limits. Green lines delineate the primordium ROIs (545 and 344 bins), shown in full color; tissue within approximately 100 µm is shown in pale colors and more distant tissue is masked. Scale bars, approximately 100 µm. (B) Expression of four auxin transport-associated loci around the primordium ROIs. (1) *AUX1*-like (LOC7487306); (2) *LAX3*-like (LOC7460939); (3) *PtrPIN1a* (LOC7486726); (4) *ABCB19* (LOC7495965). Colors show log1p(CP10K) after Gaussian smoothing with σ = 1 bin. Each gene uses one scale for both samples, with the upper limit at the 99th percentile of pooled whole-section smoothed values; colorbar extensions indicate values above the limit. ROI outlines and masking are as in A. Counts beneath the maps give the primordium bins with raw counts > 0, out of 545 (Sample1) and 344 (Sample2). Scale bars, approximately 100 µm. (C) Whole-section distribution of transcripts from the auxin-responsive *GFP* reporter (REPORTER_sGFP) in Sample1 and Sample2. Colors show log1p(CP10K) after Gaussian smoothing with σ = 1 bin (approximately 25 µm), on a shared scale. Dashed outlines mark the primordium ROIs. Before smoothing, 40 reporter MIDs were detected in 27 of 6,556 retained bins in Sample1, and 18 MIDs in 18 of 10,213 bins in Sample2. Scale bars, 500 µm. (D) Cell-cycle-associated transcriptional evidence within the primordium ROIs of Sample1 (545 bins) and Sample2 (344 bins). Each bin was assigned to one of five categories: no strong phase evidence, gray; proliferation support only, orange; S-like, blue; G2/M-like, red; mixed S/G2M, purple. Categories were assigned from family-aware cell-cycle marker modules using within-section rank criteria (Methods 2.6), without smoothing. Green lines delineate the ROIs. Scale bars, approximately 100 µm. (E) The same evidence categories mapped across all retained bins of Sample1 (6,556 bins) and Sample2 (10,213 bins). Module percentiles were referenced to the positive scores of each sample’s primordium ROI bins, so that labels inside the ROIs are identical to those in D. Green lines delineate the primordium ROIs; the black-outlined bin marks mixed S/G2M evidence. Scale bars, 500 µm. (F) Gene Ontology overrepresentation among the 1,990 upregulated and 1,584 downregulated protein-coding DEGs of the Sample1 primordium-versus-rest comparison. Up to five terms with adjusted *P* < 0.05 are shown per ontology and direction, ranked by adjusted *P* value. BP, biological process; MF, molecular function; CC, cellular component. GeneRatio is the number of intersecting genes divided by the number of query genes annotated in the corresponding ontology. Dot area represents the intersecting-gene count; color represents −log₁₀(adjusted *P*). Analyses used g:Profiler with an expressed-gene background (Methods 2.5). (G) Percentage of primordium bins assigned to each of the four positive-evidence categories in D, using denominators of 545 bins for Sample1 and 344 bins for Sample2. The no-strong-phase-evidence category is omitted. Labels show percentages rounded to one decimal place.

In a separate rooting assay, treatment with 1 μM fluridone reduced the rooting rate of ‘Ogy’ cuttings relative to the water control in all four experimental repeats. Reductions ranged from 14.98 to 23.80 percentage points, with a mean reduction of 19.22 percentage points (two-sided paired *t*-test, *t*(3) = −10.26, *P* = 0.00198; Fig. 2F).

The AR-related gene resource included 12 auxin transport-associated loci. Four of them, one each from the *AUX1*-like, *LAX3*-like, PIN and ABCB19 groups, were detected within both primordia and showed uneven spatial expression patterns (Fig. 3B). Among the 545 primordium bins in Sample1, 30 had detectable transcripts for the *AUX1*-like candidate LOC7487306, 20 for the *LAX3*-like candidate LOC7460939, and 55 for *PtrPIN1a* (LOC7486726). Among the 344 primordium bins in Sample2, the *AUX1*-like candidate was detected in 29 bins, the *LAX3*-like candidate in 6 bins, and *PtrPIN1a* in 50 bins. *ABCB19* (LOC7495965) had the broadest detection among the four displayed loci, occurring in 162 primordium bins in Sample1 and 188 in Sample2.

Transcripts from the auxin-responsive *GFP* reporter were detected sparsely in both sections (Fig. 3C). The REPORTER_sGFP feature accounted for 40 MIDs across 27 of 6,556 retained bins in Sample1 and 18 MIDs across 18 of 10,213 retained bins in Sample2. Smoothed maps showed localized reporter signal within the candidate primordium outlines and at additional positions elsewhere in each section. Given the sparse detection, reporter transcript distributions were interpreted qualitatively and separately from the endogenous hormone-response scores. Transcripts from the cytokinin-responsive *tdTomato* reporter were not detected in either Stereo-seq section.

Cell-cycle-associated transcriptional evidence was distributed among subsets of primordium bins (Fig. 3D). Bins assigned to the proliferation-support-only category accounted for 6.1% of primordium bins in Sample1 and 10.5% in Sample2. S-like evidence was assigned to 1.3% and 8.4% of primordium bins, respectively, and G2/M-like evidence to 1.7% and 2.9%. Mixed S/G2M evidence was assigned to one bin in Sample2 (0.3%) and no bins in Sample1 (Fig. 3G). Most primordium bins did not meet the criteria for strong cell-cycle evidence. These assignments describe bin-level transcriptional evidence and do not establish individual-cell phases or quiescence.

Whole-section maps based on primordium-referenced module percentiles showed cell-cycle-associated transcriptional evidence within the primordia and at additional positions elsewhere in both sections (Fig. 3E). Among the 6,011 bins outside the primordium ROI in Sample1, 202 (3.4%) were assigned to the proliferation-support-only category, 17 (0.3%) to S-like evidence and 13 (0.2%) to G2/M-like evidence. Among the 9,869 bins outside the primordium ROI in Sample2, the corresponding counts were 124 (1.3%), five (<0.1%) and one (<0.1%), respectively. No mixed S/G2M labels were assigned outside either primordium. Proliferation-support-only, S-like and G2/M-like labels each accounted for a higher proportion of bins within the primordium ROI than outside it in both sections (Supplementary Fig. 2A). The labels of all 889 primordium bins remained identical to those in the ROI-restricted analysis.

Functional enrichment of the primordium-associated DEG sets differed by section and direction of expression change. Across the six gene sets, g:Profiler recognized 31.6–40.9% of the submitted NCBI GeneIDs, and enrichment was tested on this recognized subset; in the shared sets, 95 of 299 upregulated and 104 of 254 downregulated genes were recognized (Supplementary Table S3.4.1). Among Sample1 upregulated genes, significant GO terms included cell cycle phase transition, cell cycle process, nucleic acid metabolic process, and nucleolus (adjusted *P* < 0.05; Fig. 3F). The shared upregulated set was enriched for DNA damage response, DNA repair and microtubule-end terms (Supplementary Fig. 2B), whereas the Sample2 upregulated set had no significant GO terms at the same threshold. Downregulated genes in both sections showed enrichment for transcription-related terms, including DNA-binding transcription factor activity and transcription regulator activity, as well as plasma membrane and cell periphery (Fig. 3F; Supplementary Fig. 2D). The shared downregulated set additionally showed enrichment for glutathione metabolic process, glutathione transferase activity and oxidoreductase activity (Supplementary Fig. 2B).

KEGG analysis identified five significant pathways among Sample1 downregulated genes: plant-pathogen interaction, MAPK signaling pathway - plant, linoleic acid metabolism, cutin, suberine and wax biosynthesis, and nitrogen metabolism (adjusted *P* < 0.05; Supplementary Fig. 2C). The shared upregulated set was enriched for base excision repair, while significant terms for the shared downregulated set included metabolic pathways, glutathione metabolism and phenylpropanoid biosynthesis. No significant KEGG pathways were detected for Sample1 upregulated genes or either Sample2 DEG set. With one section per sample, cross-section comparisons remained descriptive; differences in enrichment significance did not establish differences in pathway activity between sections.

### 3.5 Primordium bins show transcriptional heterogeneity and exploratory pseudotime structure

Of the 889 primordium ROI bins, 856 were retained for clustering and assigned to three expression groups: Cluster 0 (396 bins), Cluster 1 (277 bins) and Cluster 2 (183 bins) (Fig. 4A). Cluster 1 occupied much of the Sample1 ROI interior, whereas Cluster 2 formed a broad central domain in Sample2; Cluster 0 was more prominent toward ROI margins (Fig. 4B). Cluster 1 contained 242 Sample1 and 35 Sample2 bins, while Cluster 2 contained only three Sample1 bins and 180 Sample2 bins. The 33 Sample1 bins absent from clustering retained their ROI membership without receiving cluster assignments.

**Fig. 4.**
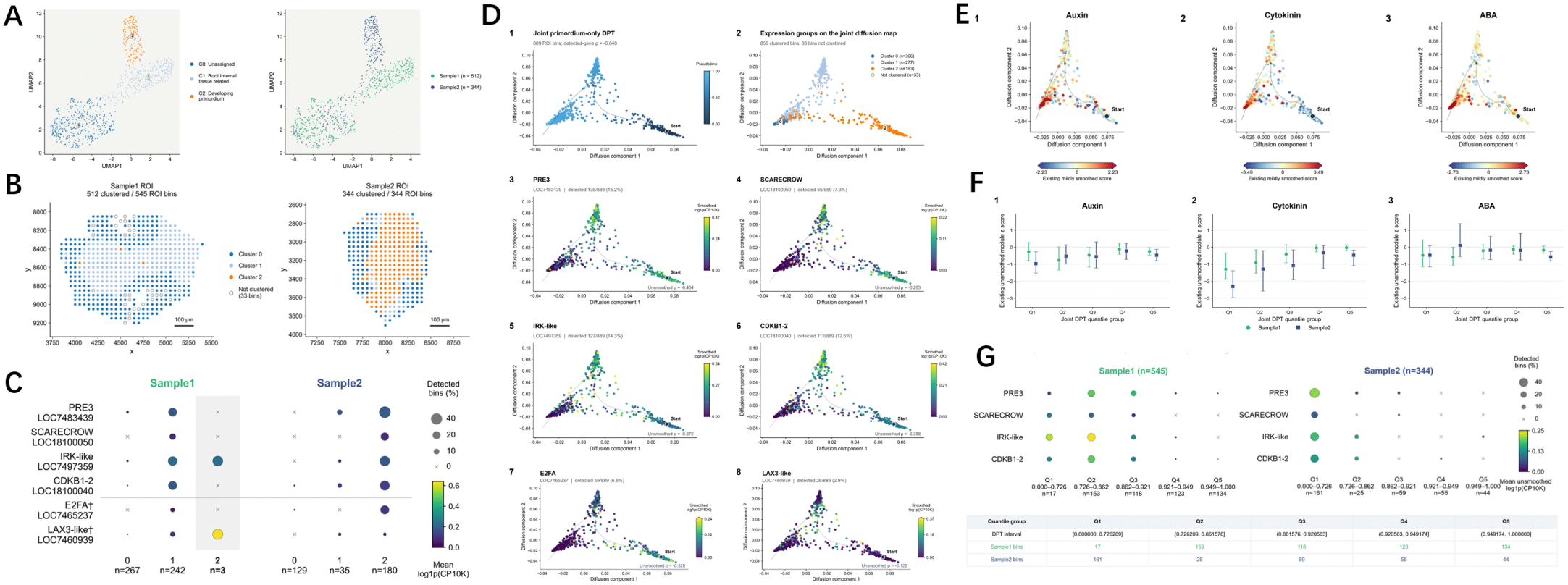
Expression heterogeneity, candidate-gene distributions and exploratory pseudotime structure within primordium ROIs. (A) Joint UMAP of the 856 clustered primordium bins, colored by expression group (left) or by sample (right; Sample1, 512 bins; Sample2, 344 bins). Marker-based provisional categories are unassigned (Cluster 0), root internal tissue related (Cluster 1) and developing primordium (Cluster 2) (Table S3.5.4). (B) Spatial distribution of the three expression groups within the Sample1 (left) and Sample2 (right) ROIs. Of the 545 Sample1 ROI bins, 512 were clustered and 33 were not (gray open circles); all 344 Sample2 bins were clustered. Axes show spatial coordinates. Scale bars, 100 µm. (C) Expression of six candidates by sample and expression group. Dot area represents the percentage of bins with raw counts > 0; color represents mean unsmoothed log1p(CP10K), including zeros, on a common scale, with CP10K normalization across the 22,874 retained genes. Crosses indicate 0% detection. The horizontal line separates the four main candidates from the two sparse candidates (†). Group sizes are given beneath the cluster labels; the shaded Sample1 Cluster 2 group contains three bins. The 33 unclustered bins are excluded. (D) The joint primordium-only DPT model included all 889 primordium bins (545 from Sample1 and 344 from Sample2). Bins are shown on diffusion components 1 and 2. (1) Bins colored by DPT on a 0–1 scale. (2) Bins colored by the expression groups in A (396 bins in Cluster 0, 277 in Cluster 1 and 183 in Cluster 2). Gray open circles indicate the 33 unclustered Sample1 bins. (3–6) Expression of PRE3, SCARECROW, IRK-like and CDKB1-2, respectively. (7, 8) Expression of the sparse candidates E2FA (LOC7465237) and LAX3-like (LOC7460939), respectively. Colors in 3–8 show log1p(CP10K) values normalized across the full 27,877-feature matrix and averaged once over the joint primordium-only DPT connectivity graph for display. Each gene has its own upper color limit at the 99th percentile, with colorbar extensions indicating values above that limit. Detection counts use raw counts > 0. In panel 1, Spearman ρ relates the number of detected genes per bin to DPT. In panels 3–8, Spearman ρ relates unsmoothed expression of each candidate gene to DPT. All correlations use the 889 primordium bins. “Start” marks the computational reference bin. Gray lines trace median coordinates across 28 pseudotime intervals after Savitzky–Golay smoothing. (E) Mildly smoothed hormone-response module scores projected onto the diffusion coordinates of the joint primordium-only DPT model shown in D. (1) Auxin, (2) cytokinin and (3) ABA. Colors show the scores on zero-centered scales with limits of ±2.23, ±3.49 and ±2.73, respectively. Colorbar extensions indicate values beyond these limits. Across all 889 bins, Spearman correlations between the mildly smoothed hormone-response scores and DPT were 0.313, 0.540 and 0.239, respectively. (F) Unsmoothed hormone-response module z-scores across five pseudotime quantile groups (Q1–Q5). (1) Auxin; (2) cytokinin; (3) ABA. Points show medians and vertical bars show the 25th–75th percentiles across bins, for Sample1 (green circles) and Sample2 (blue squares). (G) Detection and expression of the four main candidates across the same quantile groups in Sample1 (n = 545) and Sample2 (n = 344). Dot area represents the percentage of bins with raw counts > 0; color represents mean unsmoothed log1p(CP10K), including zeros, on a shared scale; crosses indicate 0% detection. The table lists the DPT interval of each group and the number of bins contributed by each sample.

The expression groups differed markedly in detection depth. Pooled across samples, the median detected-gene count was 124 for Cluster 0, 2,546 for Cluster 1, and 6,366 for Cluster 2 (Supplementary Table S3.5.4). Within each sample, we summarized the number of detected genes per bin and the total MID count per bin for each expression group (Supplementary Fig. 3C; Supplementary Table S3.5.1). The top 30 marker records from each cluster (90 records in total), together with 44 tissue-reference markers, provided uneven support for tissue identity (Supplementary Tables S3.5.2 and S3.5.3). Only four of the top 30 marker records for Cluster 0 showed higher expression relative to the pooled bins from Clusters 1 and 2; these corresponded to ribosomal RNA and uncharacterized genes. Cluster 1 included sucrose synthase and glycolytic-enzyme annotations, whereas Cluster 2 included expansin-like, XTH and cellulose-synthase annotations. Vascular and ground-tissue reference signals co-occurred, precluding assignment of resolved cell types.

Evaluation of the primordium marker panel supported the provisional categories Root internal tissue related for Cluster 1 and Developing primordium for Cluster 2, whereas Cluster 0 remained unassigned (Fig. 4A, left panel; Supplementary Table S3.5.4). *CORTEX* (LOC7467196) and *SHORT-ROOT* (*SHR*; LOC18103745) supported the Cluster 1 category, while *PtPLT1.2* (LOC7478340) and *AIL5*/*PLT5* (LOC7488963) supported a development-related PLT program in Cluster 2. These categories describe marker-associated transcriptional programs within the fixed expression groups. Their support was uneven between sections, and the two PLT-family markers do not constitute independent biological programs. The labels do not establish precise tissue identities, relative developmental stages or a Cluster 1-to-Cluster 2 transition. Unassigned bins in Cluster 0 remain distinct from the 33 bins excluded from clustering.

The four main candidates from Results 3.3 were detected predominantly in Cluster 1 in Sample1 and Cluster 2 in Sample2 (Fig. 4C; Supplementary Table S3.5.6). In Sample2 Cluster 2, detection frequencies were 40.6% for *PRE3*, 20.0% for *SCARECROW*, 32.2% for *IRK*-like and 28.9% for *CDKB1-2*. In the pooled analysis of both samples, all four candidates showed positive enrichment in Cluster 2 relative to the remaining clustered primordium bins (adjusted *P* < 0.05); *IRK*-like and *CDKB1-2* also met these criteria in Cluster 1 (Supplementary Table S3.5.5). Spatial maps showed patchy candidate expression within both ROIs (Supplementary Fig. 2E). The three-bin Sample1 Cluster 2 group provided insufficient support for stable sample-specific enrichment.

The joint primordium-only DPT analysis included all 889 ROI bins and placed the three expression groups at differing pseudotime positions (Fig. 4D, panels 1–2). Sample2 Cluster 2 occupied predominantly lower values, while Cluster 0 occurred toward higher values in both samples. In the joint model, pseudotime ranged from 0.566 to 1.000 in Sample1 and from 0.000 to 0.989 in Sample2, and Sample2 contributed 161 of 178 bins in the lowest quantile group (Supplementary Fig. 3A, panels 3–4; Supplementary Fig. 3B, panels 1–2). Pooled pseudotime correlated strongly with MID counts and detected-gene counts (Spearman *ρ* = −0.836 and −0.840, respectively; Supplementary Table S3.5.11), limiting interpretation as developmental progression.

Candidate projections and summaries across five pooled pseudotime quantile groups showed expression variation along the joint primordium-only DPT ordering (Fig. 4D, panels 3–6 and Fig. 4G; Supplementary Table S3.5.9). Unsmoothed expression showed negative pooled associations with pseudotime for *PRE3*, *SCARECROW*, *IRK*-like and *CDKB1-2* (*ρ* = −0.404, −0.293, −0.372 and −0.358, respectively). Within each section, all four genes were negatively associated with pseudotime both in the joint primordium-only DPT model and in the primordium-only DPT model fitted independently to that section (Supplementary Table S3.5.7). *E2FA* and *LAX3*-like were detected in 59 and 26 bins, respectively; *LAX3*-like showed little association with pseudotime among Sample2 bins in the joint primordium-only DPT model (*ρ* = −0.028; Fig. 4D, panels 7–8). Independently inferred pseudotimes were not aligned to a common developmental timescale.

Projection of mildly smoothed auxin, cytokinin and ABA scores onto the diffusion coordinates of the joint primordium-only DPT model showed heterogeneous distributions, with positive pooled associations with pseudotime (*ρ* = 0.313, 0.540 and 0.239, respectively; Fig. 4E, panels 1–3; Supplementary Table S3.5.8). The corresponding unsmoothed scores also showed positive pooled associations with pseudotime in the joint model (*ρ* = 0.277, 0.507 and 0.198, respectively; Fig. 4F, panels 1–3; Supplementary Tables S3.5.8 and S3.5.10). When bins from the joint model were examined separately by section, unsmoothed cytokinin-response scores showed the strongest positive association with pseudotime in both sections (*ρ* = 0.350 and 0.565 for Sample1 and Sample2, respectively). Auxin-response scores showed weaker positive associations in both samples (*ρ* = 0.202 and 0.312, respectively), whereas ABA-response scores showed positive associations of differing strength (*ρ* = 0.257 and 0.131, respectively). These results describe relative hormone-response transcription along an exploratory trajectory; sample composition and dependence on detection depth limit interpretation in terms of hormonal state transitions.

### 3.6 Transcriptional comparison of adventitious root primordia and the cambial zone

We compared each primordium with the independently delineated cambial zone, from which primordium bins were excluded (Fig. 1C, panels 3–4). The analysis included 545 primordium bins and 956 cambial bins in Sample1, and 344 and 1,115 bins in Sample2, respectively. Across the 27,877-feature raw-count matrix, median detected-gene counts in primordium and cambium were 336 and 297.5 in Sample1, compared with 1,389.5 and 85 in Sample2. Corresponding median MID counts were 505 and 462.5 in Sample1, and 2,236 and 118 in Sample2. Detection depth varied within ROIs, with a pronounced regional difference in Sample2 (Fig. 5A). Complete median and Q25–Q75 summaries are provided in Supplementary Table S3.6.3.

**Fig. 5.**
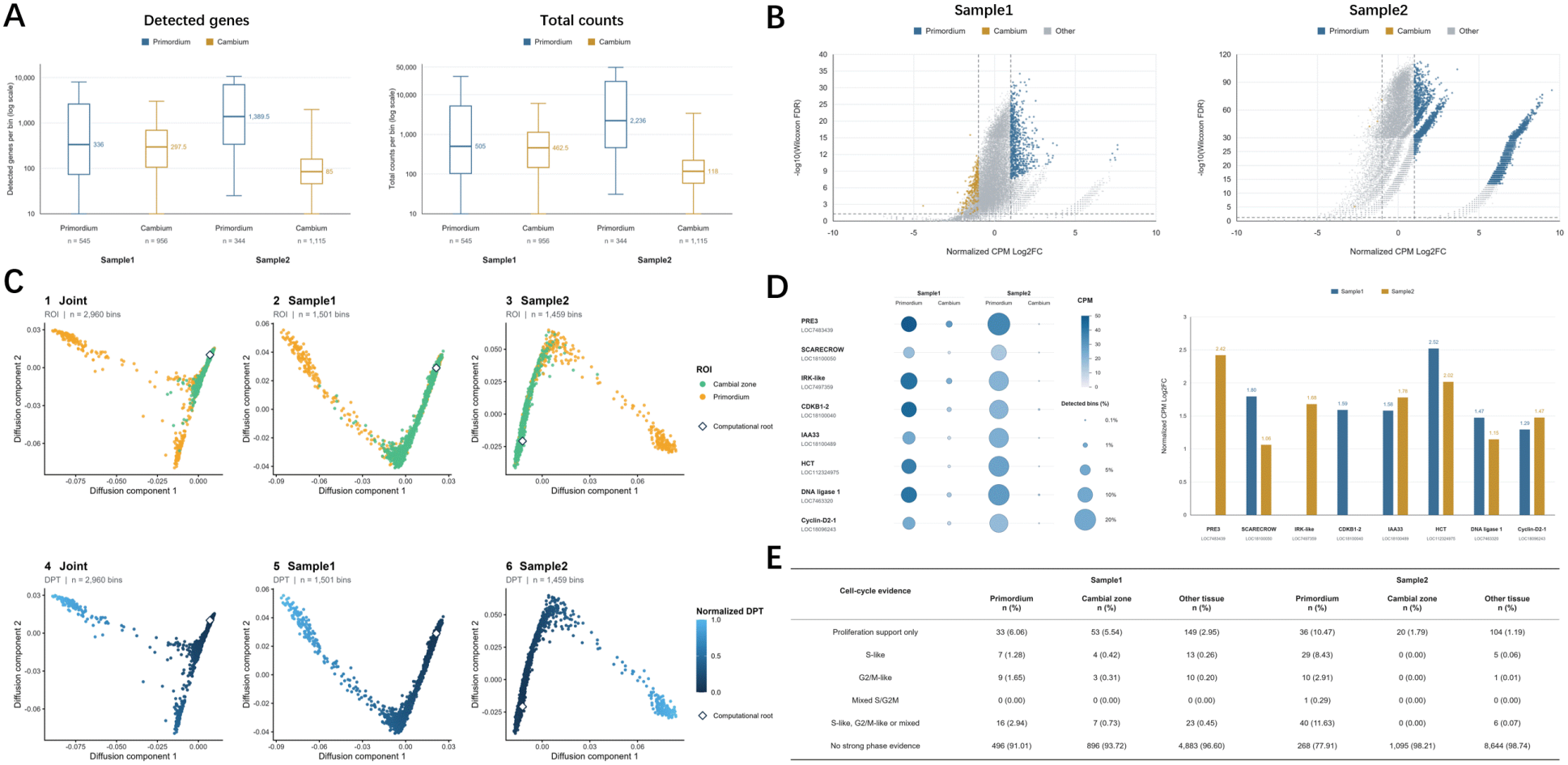
Transcriptional comparison of adventitious root primordia with the cambial zone. (A) Detection depth in the primordium and cambial-zone ROIs. Detected genes per bin (left) and total MID counts per bin (right) are shown on logarithmic scales for Sample1 (545 primordium and 956 cambial-zone bins) and Sample2 (344 and 1,115 bins). Boxes span the 25th–75th percentiles, center lines and adjacent values show medians, and whiskers extend to the minima and maxima. Summaries use all 27,877 raw-count features (Table S3.6.3). (B) Volcano plots of primordium-versus-cambium differential expression for 25,329 protein-coding genes in Sample1 (left) and Sample2 (right). The horizontal axis shows log₂[(CPM_primordium + 0.1)/(CPM_cambium + 0.1)] from pooled raw counts; the vertical axis shows −log₁₀ of the bin-level Wilcoxon FDR. Blue and gold points mark genes with higher primordium or higher cambial CPM, respectively, that meet FDR ≤ 0.05, |log₂FC| ≥ 1, maximum regional CPM ≥ 1 and detection in ≥5% of bins in the higher-CPM ROI; gray points mark all other genes. Dashed lines mark the FDR and fold-change thresholds. Vertical axes are piecewise linear, with the lower and upper halves spanning 0–15 and 15–40 in Sample1 and 0–30 and 30–120 in Sample2. In Sample1, 720 genes are primordium-higher and 212 cambium-higher; in Sample2, 3,378 and 5, respectively. (C) Diffusion maps from the primordium–cambial-zone diffusion pseudotime (DPT) models, shown on diffusion components 1 and 2. (1–3) Bins colored by ROI (cambial zone, green; primordium, orange) in the joint model (2,960 bins, comprising 2,071 cambial-zone and 889 primordium bins) and in the models fitted independently to Sample1 (1,501 bins) and Sample2 (1,459 bins), respectively. (4–6) The same coordinates colored by DPT, normalized to 0–1 within each model. White diamonds mark the computational roots. In the joint model, the root was the Sample2 cambial-zone bin with the highest weighted degree among Sample2 cambial-zone bins in the neighbor graph. Each independent model used the highest-weighted-degree cambial-zone bin in that sample’s graph. Spearman ρ between DPT and total counts per bin was 0.854, 0.932 and 0.790 for the joint, Sample1 and Sample2 models, respectively (Table S3.6.4). (D) Regional expression of eight primordium-associated genes: the four candidates from Fig. 2E and four additional representatives (*IAA33*, LOC18100489; *HCT*, LOC112324975; DNA ligase 1, LOC7463320; cyclin-D2-1, LOC18096243). Left, pooled-count CPM (color, shared linear scale of 0–50) and percentage of bins with nonzero counts (dot area) in the primordium and cambial zone of each sample. Right, CPM-based log₂FC of primordium over cambium, calculated as in B, for the 13 sample–gene records that meet all criteria listed in B. Sample1 *PRE3*, Sample1 *IRK*-like and Sample2 *CDKB1-2* did not reach |log₂FC| ≥ 1 and are not plotted. *HCT*, shikimate O-hydroxycinnamoyltransferase. Full statistics are provided in Tables S3.6.1 and S3.6.2. (E) Cell-cycle evidence categories in primordium, cambial-zone and other-tissue bins. Values are numbers of bins, with the percentage of bins in each region in parentheses. Region denominators are 545, 956 and 5,055 bins in Sample1 and 344, 1,115 and 8,754 bins in Sample2. Labels are the whole-section assignments shown in Fig. 3E. “S-like, G2/M-like or mixed” combines the three phase-associated categories.

Using the regional differential-expression criteria, 932 protein-coding genes in Sample1 and 3,383 in Sample2 met the DEG thresholds. Based on pooled CPM, 720 genes in Sample1 and 3,378 in Sample2 had higher expression in primordium, whereas 212 and 5 genes, respectively, had higher expression in cambium (Fig. 5B). For each gene, we compared the pooled-CPM direction with the direction indicated by the Wilcoxon score calculated from bin-level expression. Positive Wilcoxon scores indicated higher expression in primordium, whereas negative scores indicated higher expression in cambium. All genes with higher pooled CPM in primordium also had positive Wilcoxon scores. However, among genes with higher pooled CPM in cambium, only 5 of 212 genes in Sample1 and 1 of 5 genes in Sample2 had negative Wilcoxon scores. The remaining 207 and 4 genes, respectively, had positive scores, indicating the opposite direction (Supplementary Table S3.6.2). Thus, the two measures supported higher cambial expression for only a small subset of genes classified as cambium-higher by pooled CPM, providing limited evidence of consistent cambial enrichment. Complete statistics and cross-sample audit records are provided in Supplementary Tables S3.6.1 and S3.6.2.

All four candidates from Results 3.3 had higher CPM and detection frequencies in the primordium than in the cambium in both sections (Fig. 5D, left panel). Only *SCARECROW* met all regional differential-expression criteria in both samples, with CPM-based log₂FC values of 1.80 and 1.06. *PRE3* and *IRK*-like met these criteria in Sample2 only, whereas *CDKB1-2* did so in Sample1 only (Fig. 5D, right panel). The other three sample–gene records had FDR ≤ 0.05 but failed the log₂FC threshold of 1. Four additional representatives, annotated as *IAA33* (LOC18100489), *HCT* (LOC112324975), DNA ligase 1 (LOC7463320) and cyclin-D2-1 (LOC18096243), met all criteria in both sections. Their primordium-over-cambium log₂FC values ranged from 1.15 to 2.52, with concordant Wilcoxon, Scanpy logfoldchange and detection-fraction directions and nonzero detection in both ROIs (Supplementary Table S3.6.2). *HCT* showed higher expression in primordium than in both the remaining tissue (Supplementary Table S3.3.1) and the cambial zone. LOC7462317, annotated as RICE SALT SENSITIVE3 (*RSS3*-like) and one of the 12 genes displayed in Fig. 2D, also met the enrichment criteria against the cambial zone in both sections (Supplementary Table S3.6.1). These comparisons supported regional enrichment of the displayed representatives while showing that support for the four earlier candidates depended on the reference tissue and thresholds.

We fitted primordium–cambial-zone DPT models jointly across both sections (2,960 bins) and separately within each section. Cambial bins occupied relatively compact portions of the displayed diffusion space, overlapping with subsets of primordium bins; primordium bins extended into additional portions of each embedding (Fig. 5C, panels 1–3). Each graph was connected and used the highest-weighted-degree cambial bin within the designated sample as its computational root. Primordium and cambium median diffusion pseudotime (DPT) values were 0.146 and 0.038 in the joint model, 0.227 and 0.206 in Sample1, and 0.332 and 0.079 in Sample2 (Supplementary Table S3.6.4). However, DPT correlated strongly with MID counts recorded after technical-feature exclusion and before gene filtering (Spearman *ρ* = 0.854, 0.932 and 0.790, respectively; Fig. 5C, panels 4–6). Each analysis had independently normalized DPT and its own diffusion coordinates. With one section per sample, these depth-associated orderings described expression structure without establishing developmental direction or a cambium-to-primordium lineage.

## 4. Discussion

### 4.1 Regional RNA detection and cell-cycle evidence in AR primordia

The Stage 3 (Sample1) and Stage 2 (Sample2) sections provide spatial snapshots of AR development. Lv et al. [5] described spatial expression domains, cytokinin-responsive transcription and a putative cambium-to-primordium trajectory during poplar root regeneration. Our study extends this regional perspective by comparing primordium-associated expression with both the remaining stem tissue and an anatomically delineated cambial zone. These comparisons should be interpreted in light of regional differences in RNA detection: primordium regions had higher median MID counts than the remaining tissue, and detected-gene counts increased with MID counts (Fig. 1D; Supplementary Fig. 1C, E). Such differences may reflect regional variation in cell density, cellular RNA content and capture efficiency, and can therefore influence regional expression contrasts.

Bins with S-like or G2/M-like transcriptional evidence were proportionally more frequent within AR primordia than elsewhere in both sections, identifying phase-associated cell-cycle transcription as a regionally enriched feature of developing primordia (Fig. 3E; Supplementary Fig. 2A). In Sample1, where primordium and cambial-zone bins had similar median MID counts (Fig. 5A, right panel; Table S3.6.3), bins with phase-associated evidence were still more frequent in the primordium than in the cambial zone (Fig. 5E). The CDKB gene family encodes B-type cyclin-dependent kinases involved in plant cell-cycle regulation [30,31]. Here, the locus annotated as *CDKB1-2*, a member of the cell-cycle scoring panel, showed higher expression in primordium regions than in the remaining tissue in both sections (Fig. 2E). In synchronized *Arabidopsis* cell cultures, *CDKB1* transcript levels increased during cell-cycle re-entry and continued to rise through S phase before peaking in G2 [32], providing a family-level basis for interpreting the poplar locus as a cell-cycle-associated transcriptional signal. Overall, primordium regions in both sections showed two co-occurring features: higher MID counts than the remaining tissue (Supplementary Fig. 1C) and a higher frequency of bins with phase-associated cell-cycle evidence. These features are not independent, because detection depth can influence cell-cycle stage scoring, but they are complementary: elevated MID counts did not distinguish the primordium from the cambial zone in Sample1, whereas phase-associated evidence did. This combined profile may therefore serve as a supporting cue for locating primordium regions within stem sections, particularly when interpreted together with anatomical boundaries and patterning-related markers. Proliferation alone does not by itself ensure organized root development; during *de novo* root regeneration from *Arabidopsis* leaf explants, *wox5 wox7* mutants retained cell division but developed disorganized primordia [9].

### 4.2 Hormone-response heterogeneity and the possible role of ABA in adventitious rooting

Hormone-responsive signals showed heterogeneous spatial distributions in developing AR primordia. Fluorescence imaging revealed localized, partially overlapping DR5-driven eGFP and TCSn-driven tdTomato signals in primordium-associated tissue (Fig. 1A). Within the Stereo-seq sections, endogenous hormone-response module scores described regional transcriptional patterns (Fig. 3A), while DR5-driven *GFP* reporter transcripts provided an additional spatial readout of auxin responsiveness (Fig. 3C). *GFP* reporter transcripts were sparse and occurred both within primordia and elsewhere in each section. Auxin-module scores showed lower-scoring regions in the primordium interiors and localized higher-scoring patches toward portions of the margins (Fig. 3A, panels 1–2). These different spatial patterns may partly reflect the distinct transcriptional responses captured by the synthetic reporter and the endogenous gene module. DR5 drives reporter expression through a synthetic arrangement of auxin-response elements (AuxREs), and changes to these elements can alter reporter sensitivity and expression domains [33]. Endogenous auxin-responsive genes exhibit cell-type-dependent induction and repression, providing a broader and more heterogeneous transcriptional response than a single synthetic promoter [34].

Among the three hormone modules, cytokinin showed the largest difference in median module *z*-scores between the primordium and the remaining tissue. Scores were below the section mean across most of the Sample2 primordium (median *z* = −1.45, compared with −0.06 in the remaining tissue), whereas the Sample1 primordium showed a smaller difference (−0.18 and −0.07, respectively; Fig. 3A; Supplementary Table S3.4.2). Within primordia, cytokinin-module scores also showed the strongest negative correlation with MID counts per bin among the three modules (*ρ* = −0.50 and −0.64 for Sample1 and Sample2, respectively; Table S3.5.8). Negative *z*-scores identify bins with module scores below the mean score of their section. Among primordium bins with negative cytokinin-module *z*-scores, 58.9% in Sample1 and 40.3% in Sample2 did not contain detected transcripts from the cytokinin-module genes. Some negative-score bins contained transcripts of annotated cytokinin-response regulators. Ten loci annotated as type-A response regulators, a family whose members are rapidly induced by cytokinin in *Arabidopsis* [35,36], collectively accounted for 197 and 459 MIDs in 102 of 545 and 151 of 344 primordium bins in Sample1 and Sample2, respectively. Most of these MIDs occurred in negative-score bins (133 of 197 and 416 of 459, respectively). TCSn-driven *tdTomato* transcripts were not detected in either Stereo-seq section, although tdTomato fluorescence was observed in primordium-associated tissue of a separately imaged specimen (Fig. 1A, panels 2–4). TCSn combines synthetic type-B response regulator-binding motifs with a minimal promoter [37], so reporter transcript abundance need not track that of individual endogenous cytokinin-responsive genes. The lack of detected tdTomato transcripts may reflect low reporter transcript abundance combined with sparse capture, consistent with the limited detection of the auxin-responsive *GFP* reporter, which yielded only 40 and 18 MIDs across the two sections (Fig. 3C).

Basal ABA participates in plant growth and development under non-stress conditions, providing a physiological context for its involvement in adventitious rooting [38]. The effects of ABA on adventitious rooting vary with concentration and experimental conditions. Exogenous ABA suppressed adventitious root formation in *Arabidopsis* hypocotyls at concentrations of 0.25 μM or higher [11]. In cucumber (*Cucumis sativus*) hypocotyl explants, 0.05 μM ABA increased adventitious root number and length, whereas 1 μM ABA reduced both relative to untreated controls [12]. Under drought stress, ABA also promoted adventitious rooting in cucumber, with the greatest response among the tested concentrations observed at 0.5 μM [39]. Lu et al. [40] reported lower endogenous ABA levels in easy-to-root poplar (*Populus* × *euramericana*) than in difficult-to-root American chestnut (*Castanea dentata*) cuttings. In our experiments, a 1-min basal treatment with 50 μM ABA did not affect the rooting rate of ‘Ogy’ cuttings which is readily form adventitious roots without exogenous auxin induction (data not shown here). However, treatment with 1 μM fluridone, an inhibitor of endogenous ABA biosynthesis, significantly reduced the rooting rate of ‘Ogy’ cuttings (Fig. 2F). This reduction is consistent with the hypothesis that a basal level of endogenous ABA is needed to support adventitious root formation in ‘Ogy’. Localized positive ABA-response scores also occurred near parts of the primordium margins (Fig. 3A, panels 5–6), indicating that ABA-response-associated genes were expressed in these regions, although similar scores were observed in adjacent tissue and the cause of this expression remains unknown. This hypothesis warrants further investigation, as the fluridone response does not establish an ABA-specific requirement: fluridone affects carotenoid biosynthesis and has promoted adventitious rooting in other experimental systems [41]. In cucumber, ABA-promoted rooting was accompanied by increased carbohydrate accumulation and changes in sugar-metabolism-related enzymes and gene expression [12]. Whether comparable metabolic changes contribute to ABA-associated rooting responses in ‘Ogy’ remains to be determined.

### 4.3 Prioritizing candidates for AR development through regional expression comparisons

The annotations of the four primordium-enriched candidates (Fig. 2E) suggest potential roles in root meristem establishment and in the spatial control of cell division. In *Arabidopsis* lateral root primordia, SCARECROW (SCR)-dependent periclinal divisions contribute to quiescent-center precursor formation [42]. In rooting-competent cuttings of *Pinus radiata* and *Castanea sativa*, auxin increased SCARECROW-LIKE transcript abundance before cell division resumed, providing related GRAS-family context for woody adventitious rooting [43]. *Arabidopsis PRE3*, also known as *TMO7*, is expressed in root and shoot meristems, and *PRE3*-overexpressing lines show defects in lateral root development [44]. *TMO7* is a direct transcriptional target of MONOPTEROS, and its mobile protein participates in embryonic root initiation [45]. *Arabidopsis* IRK shows polarized localization and restricts specific root cell divisions; *irk* mutants exhibit excess divisions in the ground tissue stem cells and endodermis [46]. At the family level, the *CDKB1-2* annotation connects this candidate to *Arabidopsis* B1-type CDKs, which form complexes with CYCD6;1 that phosphorylate RBR in the SCR–RBR regulatory circuit [47]. These relationships offer hypotheses for functional testing, but regional expression enrichment alone does not establish how these candidates contribute to the regulation of adventitious root formation, and their involvement in specific regulatory circuits remains to be verified.

Reference-tissue comparisons provide additional evidence for evaluating these candidates. Among the four annotation-selected candidates, only *SCR* met the respective differential-expression criteria for primordium enrichment against both reference tissues in both sections (primordium versus remaining tissue: FDR < 0.05, |log₂FC| ≥ 1 and CPM ≥ 1 in the higher-expression region; primordium versus cambium: FDR ≤ 0.05, |log₂FC| ≥ 1, CPM ≥ 1 and detection in ≥ 5% of bins in the higher-CPM region; Fig. 2E; Fig. 5D). These comparisons were not matched for bin-level detection depth, and Sample2 cambial counts were low for several candidates, including *SCR* and *HCT* (LOC112324975) (Supplementary Tables S3.6.1 and S3.6.3). The developmental context discussed above and the observed primordium enrichment motivate spatial validation of *SCR* expression within developing primordia. RNA in situ hybridization, including hybridization chain reaction (HCR)-based detection, could identify the primordium cell layers contributing to this enrichment and determine whether expression is restricted to domains involved in meristem organization. For *PRE3*, *IRK*-like and *CDKB1-2*, comparisons that did not meet all criteria failed only the fold-change threshold, with pooled CPM remaining higher in primordia than in the corresponding reference tissues. In each section, *HCT* also met the criteria for primordium enrichment relative to the cambium and to the remaining tissue (Fig. 5D; Supplementary Tables S3.3.1 and S3.6.2). The reference annotation links this candidate to the *P. trichocarpa* locus Potri.018G105500, designated *PtHCT2*. *PtHCT2* is highly expressed in roots, and its sequence variation and leaf expression are associated with leaf caffeoylquinic acid abundance [48]. Localizing its transcripts within primordia could identify the cell layers that express it and provide a basis for testing whether caffeoylquinic acid metabolism contributes to AR development. *IAA33*, DNA ligase 1 and cyclin-D2-1 also showed primordium-over-cambium support in both sections (Fig. 5D; Supplementary Table S3.6.2). *RSS3*-like (LOC7462317) was among the 12 shared primordium-enriched genes selected by effect size and showed higher regional CPM and detection frequencies in primordia than in the remaining tissue in both sections (Fig. 2D; Supplementary Table S3.3.1).

*RSS3*-like also met the enrichment criteria against the cambial zone in both sections, extending its expression support across both reference tissues (Supplementary Tables S3.6.1 and S3.6.2). Its annotation provides an additional rationale for follow-up because rice RSS3 restricts jasmonate-induced gene expression through interactions with JAZ and class-C bHLH factors and is associated with root elongation and cell-wall properties [49,50]. These expression patterns make *RSS3*-like a candidate for spatial validation by in situ hybridization or reporter analysis. Also, because several poplar loci are annotated as *RSS3*, sequence comparison and phylogenetic analysis are needed to determine whether LOC7462317 is an ortholog of rice *RSS3*. Functional assays are also needed to test whether LOC7462317 similarly restricts jasmonate-induced gene expression.

Regional comparisons provided more specific leads on AR formation through *IAA33*- and *WOX13*-annotated loci. In poplar cuttings, the PabIAA33–PabARF16 module positively regulates *PabWOX13* expression, and *PabWOX13* overexpression leads to earlier root primordium formation and a greater number of primordia [4]. Here, the *IAA33*-annotated LOC18100489 met all regional differential-expression criteria against the cambial zone in both sections (Fig. 5D; Supplementary Table S3.6.2). The *WOX13*-annotated LOC7492128 also had higher pooled CPM in primordia in both sections, although its log₂FC values of 0.59 and 0.72 remained below the fold-change threshold (Supplementary Table S3.6.1). These annotation-based candidates warrant spatial localization and functional testing to determine their roles in AR formation.

### 4.4 Transcriptional heterogeneity and the interpretation of pseudotime

Expression was also spatially structured within primordia. Among clustered primordium bins, the four candidates were detected predominantly in Cluster 1 of Sample1 and Cluster 2 of Sample2; *SCR* detection was confined to these two sample–cluster groups (Fig. 4C; Supplementary Table S3.5.6). These groups had the highest median MID counts and detected-gene counts among primordium clusters within their respective sections (Supplementary Fig. 3C). Cluster 0 was more prominent toward ROI margins, qualitatively consistent with the lower MID counts observed along parts of these margins (Fig. 4B; Fig. 1C, panels 5–6). At the group level, Cluster 1 showed *CORTEX* and *SHORT-ROOT* reference-marker signals along with sucrose synthase and glycolytic-enzyme annotations. Cluster 2 showed *PtPLT1.2* and *AIL5*/*PLT5* signals alongside cell-wall-related annotations (Supplementary Tables S3.5.2 and S3.5.4). These marker combinations describe relative expression patterns rather than exclusive expression domains. Cluster composition was strongly biased by sample: Cluster 1 consisted mainly of bins from Sample1, the Stage 3 section, whereas Cluster 2 consisted almost entirely of bins from Sample2, the Stage 2 section (Fig. 4A, right panel; Supplementary Table S3.5.4). In poplar, *PtAIL1* positively regulates adventitious root formation: overexpression increased adventitious root number, whereas RNAi-mediated downregulation delayed rooting [51]. This evidence provides family-level functional context for the *PtPLT1.2* and *AIL5*/*PLT5* signals in Cluster 2. With one section per stage, developmental-stage effects are confounded with sample identity, while differences in detection depth further complicate interpretation. Whether these signals localize to specific primordium cell layers, and whether their distribution changes with developmental stage across independent samples, remains to be tested.

Lv et al. [5] inferred a putative pseudotemporal trajectory from cambium to root primordium cells in poplar. In our analyses, both primordium-only DPT and primordium–cambial-zone DPT yielded orderings strongly associated with detection depth (Supplementary Tables S3.5.11 and S3.6.4). In the joint primordium-only DPT model, the trajectory group containing the root comprised a subset of Sample2 Cluster 2 bins and had the highest median number of detected genes among the trajectory groups, limiting the interpretation of low pseudotime values as an independent indicator of developmental stage. In the section-specific primordium–cambial-zone DPT models, the primordium and cambial zone had similar median MID counts and median pseudotime values in Sample1, whereas both measures differed markedly between regions in Sample2 (Supplementary Tables S3.6.3 and S3.6.4). Despite this difference between sections, pseudotime correlated strongly with per-bin MID counts in both section-specific models (Spearman *ρ* = 0.932 for Sample1 and 0.790 for Sample2) and in the joint primordium–cambial-zone DPT model (*ρ* = 0.854; Supplementary Table S3.6.4). Cambial-zone bins partly overlapped with primordium bins in the displayed diffusion projections (Fig. 5C, panels 1–3), but these expression relationships did not resolve a cambium-to-primordium lineage.

### 4.5 Study limitations and future directions

The scope of inference is limited by sampling, spatial resolution and read assignment. With one section per developmental stage, stage-associated differences cannot be separated from sample effects, and spatial bins do not constitute independent biological replicates. Bin-level tests provide exploratory evidence for within-section contrasts, and unmodeled spatial dependence among neighboring bins can overstate statistical significance. Regional patterns may reflect mixed cellular contributions within bins of approximately 25 × 25 µm, variation in cell density, RNA content and capture efficiency, and uncertainty in anatomical boundaries. Cambial counts in Sample2 were low for several candidates, including SCR and HCT (LOC112324975) (Supplementary Tables S3.6.1 and S3.6.3). Because the primordium and cambial bins were not matched for detection depth, these counts alone cannot establish how much of the observed difference reflects lower expression in the cambium. Approximately one-third of clean reads were classified as confidently mapped, while most remaining reads were reported as multi-mapped (Fig. 1B). Sequence similarity among duplicated *Populus* loci retained after whole-genome duplication [52] and among multi-copy rRNA genes may contribute to ambiguous assignment. Divergence between the hybrid material and the *P. trichocarpa* reference may further affect mapping and quantification. Across these six sets, which comprised the upregulated and downregulated genes from each section’s primordium-versus-rest comparison and the corresponding overlaps between sections, g:Profiler recognized 31.6–40.9% of the submitted NCBI GeneIDs, limiting functional enrichment analysis to recognized genes annotated in the relevant collection (Supplementary Table S3.4.1). The available analysis records do not fully document the exact gene sets used for hormone-module scoring or the implementation used to construct the primordium-only diffusion graph, limiting exact reproduction of those steps. Biological replication using independent cuttings at each stage, higher-resolution RNA localization and sensitivity analyses addressing detection depth and anatomical boundaries would help assess the robustness of regional patterns. Read-assignment audits, realignment of reads to references more closely matched to the hybrid’s parental species and candidate orthology checks would clarify gene-level interpretation. Candidate perturbation and independent assays of DNA synthesis and mitotic activity could test the hypothesized roles of candidate genes in AR formation and the cell-cycle associations, respectively. ABA quantification following fluridone treatment, with matched water-control cuttings, and fluridone–ABA rescue experiments could help distinguish ABA-related contributions to rooting from other effects of fluridone. Within these limits, the present study provides a spatial description of developing AR primordia and uses complementary reference tissues to prioritize candidates for functional testing.

## Data availability

The raw Stereo-seq reads from the two *Populus* × *euramericana* ‘Ogy’ stem sections analyzed in this study have been deposited in the NCBI Sequence Read Archive under BioProject accession PRJNA1574069. The reads will be accessible through the BioProject record upon public release.

## Acknowledgments

The project was jointly funded by the US Department of Agriculture’s National Institute of Food and Agriculture program (Grant No. 2022-11022) and the Creative Inquiry program at Clemson University. The contents of this publication are the sole responsibility of the authors and do not necessarily reflect the official views of the funding agencies.

## Declaration of AI Use

The authors used ChatGPT-6 and Claude to assist in writing code to generate figures and tables from the underlying data using reproducible analytical, computational or statistical methods, as well as in reviewing the data and revising the manuscript.

## Conflict of Interest

The authors declare no conflict of interest.

## Notes

### Competing Interest Statement

The authors have declared no competing interest.

